# Chaperones maintain cellular homeostasis *in vivo* by suppressing aggregation

**DOI:** 10.64898/2026.12.27.777023

**Authors:** P. S. Pal, D. Thirumalai, Changbong Hyeon

## Abstract

Molecular chaperones assist the folding of proteins and RNA *in vivo*, in which productive folding competes with misfolding and aggregation. It is generally assumed that chaperones suppress aggregation, thus facilitating the maintenance of cellular homeostasis. However, a quantitative criterion for chaperone-mediated suppression of aggregation remains largely unexplored. The theoretical framework, based on the iterative annealing mechanism (IAM) for assisted folding, shows that chaperones preferentially recognize and disrupt functionally incompetent misfolded conformers, thereby offering them multiple opportunities to fold. By building on the idea that chaperone-mediated resetting of misfolded conformers prevents the onset of aggregation, we derive an inequality that defines a nonequilibrium kinetic boundary for chaperone-regulated homeostasis. The inequality is expressed in terms of measurable quantities, namely, the yield of spontaneous folding, chaperone selectivity of the misfolded states, and their propensity to aggregate. The well-studied substrates, such as mitochondrial malate dehydrogenase, rhodanese, and group I intron ribozyme, satisfy the inequality under *in vivo* conditions. Notably, Cpn60, the chloroplast homolog of bacterial GroEL, which acts on non-native states of Rubisco, is found to operate near the kinetic boundary separating homeostasis condition and aggregation, suggesting that chloroplast proteostasis is maintained close to the kinetic limit at which Cpn60 activity is sufficient to prevent Rubisco aggregation. The plausible implications for the homeostasis of intrinsically disordered proteins are outlined.

**SIGNIFICANCE:** Molecular chaperones are key components for cellular homeostasis. By utilizing the theoretical framework based on the iterative annealing mechanism for chaperone-facilitated folding, we derive a non-equilibrium kinetic diagram of states that expresses the minimal level of chaperone activity required to suppress aggregation. It is shown that modest chaperone activity prevents aggregation of a few well-studied proteins and ribozyme. Remarkably, the homeostasis of Rubiso by the chloroplast Cpn60 is found to operate near the theoretical limit of instability that separates aggregation-prone and aggregation-free regions. The diagram of states is a quantitative expression of the capacity of chaperones beyond which cellular stresses can trigger the proteostasis collapse, a process potentially linked to aging and neurodegenerative diseases.

## INTRODUCTION

Cellular homeostasis, which refers to synthesis, folding, post-translational modification, and degradation of biomolecules, is required for proper cellular function. These are essential regulatory processes in all living organisms, from bacteria to humans (1–3). The first step is the synthesis of protein or RNA, which proceeds as described by the central dogma. The functionally competent three-dimensional structure of a protein or an RNA is encoded in the sequence. However, it is not guaranteed that folding to the native state, with sufficient yield, without being kinetically trapped in a manifold of nonnative (or misfolded) intermediates, as envisioned by Anfinsen, is always spontaneous. Indeed, spontaneous folding could be a highly demanding task (4, 5), especially for stringent substrates, the ones that do not fold readily with sufficient yield under cellular conditions. More importantly, if the non-native (or misfolded) conformations accumulate beyond a threshold protein concentration, they could nucleate to produce biologically deleterious disease-causing aggregates (6–8). To ensure folding of biopolymers under non-permissive conditions in which the yield of the native material is low, nature has evolved molecular chaperones, class of biological machines that rescue recalcitrant proteins or RNA. Typically, many chaperones consume copious amount of energy that is coupled with ATP-driven catalytic cycle, and interactions with substrate molecules (9). In well studied bacterial chaperone GroEL, the ATP-driven complex allosteric transitions results in the sequestration or remodeling of aggregation-prone nonnative substrates (10, 11).

Theoretical and experimental studies have demonstrated that the iterative annealing mechanism (IAM) (12, 13) is at work as a unified working principle of chaperone-facilitated folding for both proteins and RNA. The IAM has established that the repeated actions of molecular chaperones effectively increases the flux to the native state, enabling the supply of functionally viable substrates to meet cellular demands (9, 12, 14–17). One of the natural outcomes of the IAM is that chaperones suppress aggregation of non-native conformations. To keep aggregation at bay, it is necessary that the chaperone machinery sequesters or remodels misfolded states on timescale that is faster than the time (inverse of the pseudo order rate) needed for the onset of aggregation (18). Furthermore, overexpression of GroEL/ES rescues deleterious DHFR mutants by association with non-native states, thereby ensuring proteostasis or protein quality control (19). However, a quantitative criterion for chaperone suppression of aggregation is unknown. In particular, how the chaperone function is affected by aggregation under cellular conditions has not been explored.

In this study, after reviewing the theoretical background of the kinetic partitioning mechanism (KPM) (20–22) and IAM, we formulate a theory to quantify the interplay between chaperone activity and aggregation. We derive a kinetic criterion, expressed in terms of experimentally measurable quantities, for the suppression of biomolecular aggregation by incorporating a minimal model of aggregation within the IAM framework. Although protein chaperones have garnered most of the attention, our unified theory also explains the efficient function of RNA chaperones (DEAD-box proteins) under *in vivo* conditions. This criterion not only clarifies the nonequilibrium nature of chaperone-mediated folding of biopolymers but also highlights its role in maintaining aggregation-resistant cellular homeostasis (10), thereby advancing our current understanding of homeostasis using a quantitative theory.

## MATERIALS AND METHODS

### Theoretical Background

Let us first review the theoretical underpinnings of the kinetic partitioning mechanism (KPM) (20–22) and IAM, which is needed to formulate the mechanism of suppression by chaperones under cellular conditions. The KPM illustrates biomolecular folding on rugged folding landscapes characterized by multiple local minima separated by large kinetic barriers. Upon collapse of the unfolded state ensemble ({U}), a fraction Φ of molecules reach the native state (N) rapidly on time scale on the order of collapse time. The remaining fraction (1 − Φ) is kinetically trapped into the manifold of misfolded states ( {M} ) (Fig. 1). The kinetic partition factor Φ (21, 23), is expressed in terms of the ratio of the two rates,

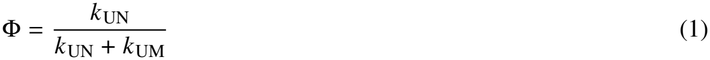

**Figure 1:**
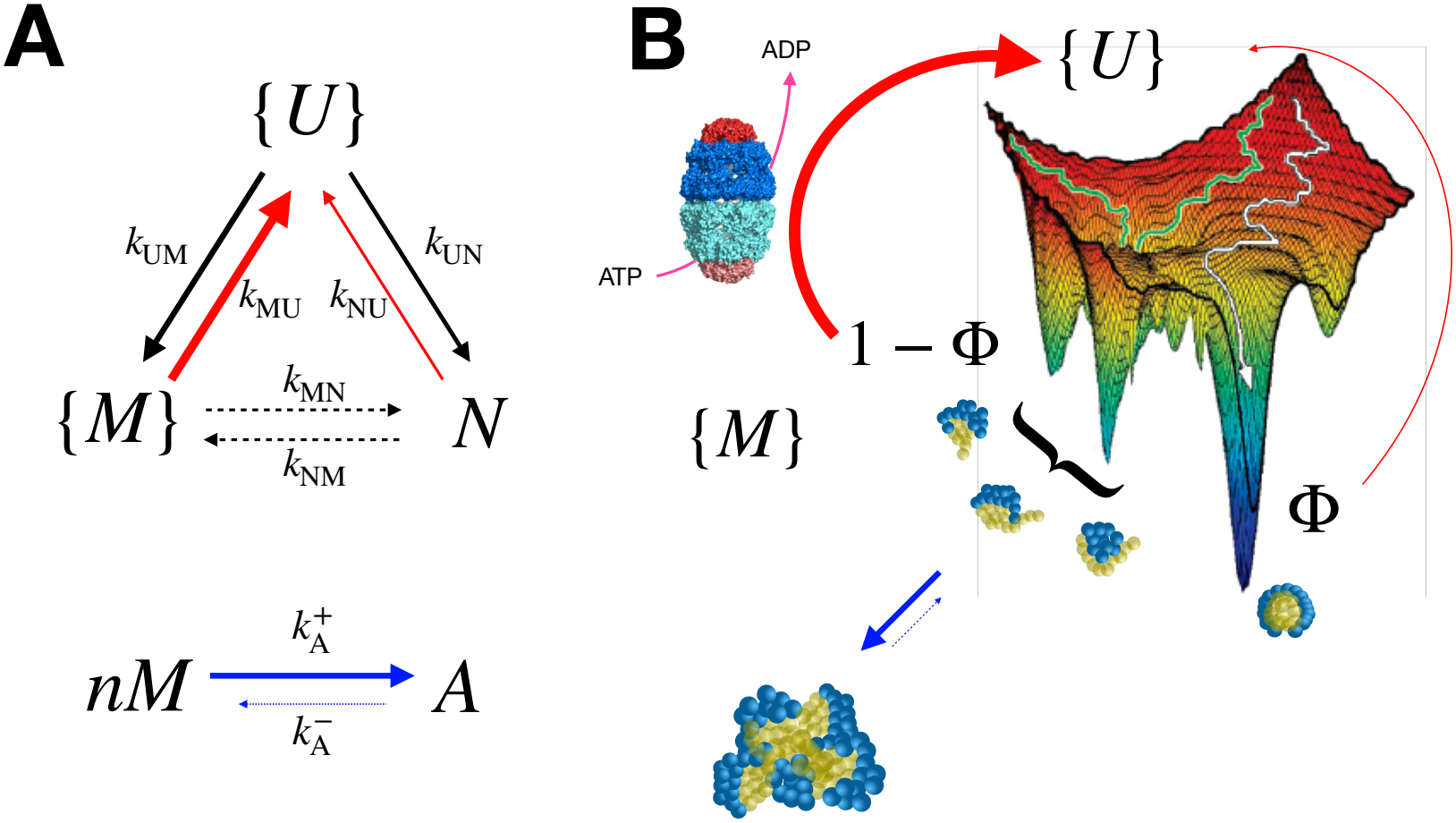
Rugged energy landscape of protein folding and the iterative annealing mechanism coupled with aggregation process. (A) A minimal kinetic model for IAM is depicted on the top. Energy consuming processes of protein unfolding by the action of molecular chaperones are marked with the reaction pathways highlighted in red. (B) Illustration of folding and chaperone-mediated resetting of folding process in rugged energy landscape in the presence of protein aggregation.

where *k*_XY_ (= *k*_X → Y_) is the transition rate from the state X to Y. Thus, the native state is reached via heterogeneous, parallel routes involving molecules that fold rapidly and those whose folding kinetics is slow. The KPM implies that the folding kinetics is multi-phasic, 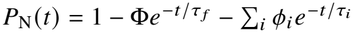. This behavior is ubiquitously observed in both protein and RNA folding kinetics measurements (4, 24–32). Here, the summation ∑_*i*_ *ϕ*_*i*_ is over all the subpopulations arising from the misfolded states, satisfying ∑_*i*_ *ϕ*_*i*_ = 1 − Φ. Folding along the fast track associated with U → N is clearly separated in time from the slow track folding. The latter requires surmounting free energy barriers from {M} to N (*τ*_*f*_ ≪ {*τ*_*i*_ }). For instance, in lysozyme, *τ*_*f*_ ≈ (5 – 10) ms and slow track folding occurs with *τ*_*s*_ ≈ 400 ms (33). The time scale separation between fast and slow track folding is more dramatic in *Tetrahymena* ribozyme (*τ*_*f*_ ≈ 1 s and *τ*_*s*_ ≈ hours) (25, 28, 34). If the barriers are substantial, resulting in dramatic reduction in *k*_MN_ and *k*_NM_, the dynamics along the pathway of M → N would be sluggish. To circumvent the slow kinetics on rugged folding landscapes and speed up the generation of functionally viable species with sufficient yield, organisms recruit free-energy consuming cellular machineries that operate out of equilibrium (9, 15).

Molecular chaperones rescue proteins and RNA from kinetic traps and helps them reach a functionally competent native state within a biological time (9, 14, 15, 35). For chaperone-mediated protein folding, two alternative, but not mutually exclusive, mechanisms have been suggested: (i) GroEL/ES chaperonin enhances the native state formation by encapsulating the misfolded substrate protein inside GroEL cavity. In this scenario GroEL/ES acts merely as a passive anti-aggregation device (36–42). (ii) According to IAM, protein chaperones (GroEL/ES in particular) actively recognize and mechanically disrupt the misfolded structures (17, 18, 43–49). Although the two mechanisms have been debated in the context of protein chaperones, chaperoning action of RNA chaperones, such as DEAD-box proteins, CYT-19 and CsdA, is comparatively straightforward. These proteins exhibit helicase activity, unwinding surface protruded helices or disrupting tertiary motifs (50–53).

In the framework of IAM, the action of chaperones on substrate molecules effectively enhances the dynamical processes involving *k*_MU_ and *k*_NU_ in Fig. 1A. The efficacy of the action of molecular chaperone, which stochastically resets the {M} and N states back to the {U} state, is dictated by the ratio of chaperone-mediated unfolding rates for substrate in the native and nonnative states,

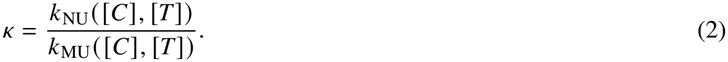

The value *κ* varies with the concentrations of chaperone ([ *C*] ) and ATP ( [*T*] ). At typical physiological conditions [*C* ] ≈ (0.5 − 5) *µ*M and [*T*] ≈ 1 mM, the values of *κ* for GroEL with respect to stringent proteins with small Φ, such as ribulose bisphosphate carboxylase (Rubisco), mitochondrial malate dehydrogenase (mtMDH), and rhodanese are an order of magnitude smaller (*κ* ≈ (1 – 10) × 10^−4^) than that for CYT19 with respect to *Tetrahymena* ribozyme (*κ* ≈ (5.6 – 73) × 10^−3^) (see Table 1). The smaller value of *κ* for GroEL explains the finding that GroEL acts exclusively on nonnative states of *E. coli* proteins (54). RNA chaperones recognize both native and misfolded structures.

**Table 1:** Selectivity (*κ* value) of molecular chaperones with respect to substrate molecules estimated based on the parameter values determined from the fits to experimental data (15). By assuming that chaperone-mediated resetting results from two-step process, (i) binding of chaperone to substrate molecule and (ii) ATP hydrolysis, the value of *k*_XU_ is obtained using 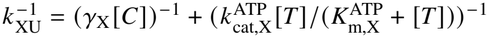 (15) with an assumption of [*C*] = (0.5 − 5) *µ*M and [*T* ] = 1 mM.

|  | GroEL/Rubisco | GroEL/mtMDH | CYT-19/*Tetrahymena* ribozyme |
|---|---|---|---|
| *γ*<sub>N</sub> (*μ*M<sup>−1</sup>min<sup>−1</sup>) | 2.7 | 10<sup>−3</sup> | 0.11 |
| *γ*<sub>M</sub> (*μ*M<sup>−1</sup>min<sup>−1</sup>) | 389 | 1.7 | ≳ 50 |
| *k*<sub>cat,N</sub><sup>ATP</sup> (min<sup>−1</sup>) | 0.02 | > 0.1 | > 10 |
| *k*<sub>cat,M</sub><sup>ATP</sup> (min<sup>−1</sup>) | 48 – 52 | > 20 | > 10 |
| *K*<sub>m,N</sub><sup>ATP</sup> (*μ*M) | < 40 | < 2000 | > 1 |
| *K*<sub>m,M</sub><sup>ATP</sup> (*μ*M) | 60 – 145 | < 2000 | > 1 |
| *k*<sub>NU</sub> (min<sup>−1</sup>) | (1.89 – 1.92) × 10<sup>−2</sup> | (0.49 – 4.3) × 10<sup>−3</sup> | 0.054 – 0.52 |
| *k*<sub>MU</sub> (min<sup>−1</sup>) | 41 – 48 | 0.75 – 3.7 | 7.13 – 9.60 |
| *κ* | (3.9 – 4.7) × 10<sup>−4</sup> | (1.3 – 57) × 10<sup>−4</sup> | (5.6 – 73) × 10<sup>−3</sup> |

The yield of the native state after *p* trials of folding, for a given value of *κ* (0 < *κ* < 1), can be derived using the IAM framework (*p* ≥ 1) (9, 13, 15, 35, 55)

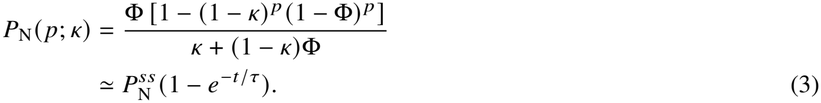

Here, the second line was obtained using (1 − *κ*) ^*p*^ (1 − Φ) ^*p*^ *≃ e*^−[*κ*+(1−*κ* )Φ] *p*^ for *κ* + (1 − *κ*)Φ ≪ 1 and *p* = *t*/*τ*_*o*_ ≫ 1 with *τ*_*o*_ denoting the period of chaperone cycle (*τ*_*o*_ ≈ 2 sec for the functional symmetric football-like GroEL-GroES_2_ complex in the presence of substrate proteins (56)). The prefactor 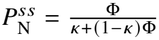 is the steady-state yield. The relaxation time to reach the steady state is given by *τ* = *τ*_*o*_ [*κ* + (1 − *κ*)Φ]^−1^. It is noteworthy that 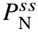 differs fundamentally from the Boltzmann ratio between N and M, 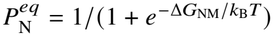, which reflects the nonequilibrium nature of chaperone cycle.

### Homeostasis Criterion

Here, we present the derivation of our key relation, summarized in Eq. (17), which specifies the condition for chaperone activity to suppress aggregation. The relation combines the three state model of chaperone-facilitated folding of substrate molecule with a minimal model for substrate aggregation. The need for chaperones arises if Φ (Eq. (1)), a feature of spontaneous folding, is much less than unity (Table 2).

**Table 2:**
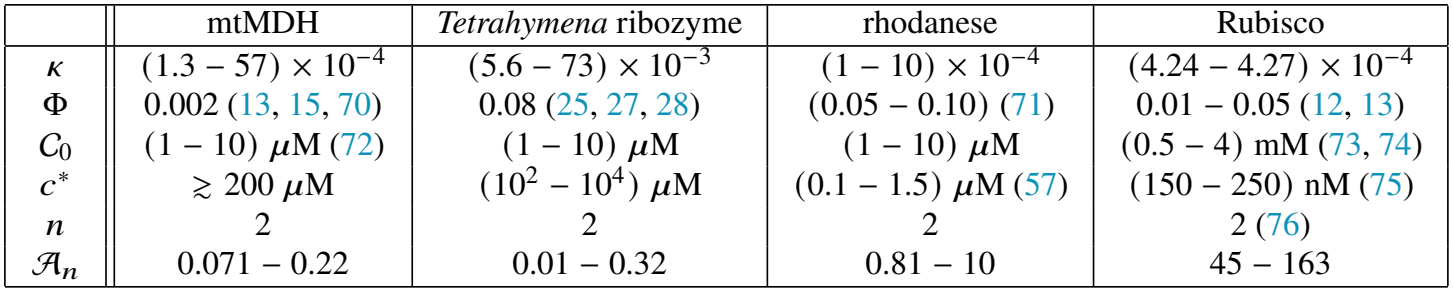
Parameters for chaperone-mediated suppression of aggregation

|  | mtMDH | *Tetrahymena* ribozyme | rhodanese | Rubisco |
|---|---|---|---|---|
| *κ* | (1.3 – 57) × 10<sup>-4</sup> | (5.6 – 73) × 10<sup>-3</sup> | (1 – 10) × 10<sup>-4</sup> | (4.24 – 4.27) × 10<sup>-4</sup> |
| Φ | 0.002 (13, 15, 70) | 0.08 (25, 27, 28) | (0.05 – 0.10) (71) | 0.01 – 0.05 (12, 13) |
| 𝒞<sub>0</sub> | (1 – 10) μM (72) | (1 – 10) μM | (1 – 10) μM | (0.5 – 4) mM (73, 74) |
| *c*<sup>\*</sup> | ≳ 200 μM | (10<sup>2</sup> – 10<sup>4</sup>) μM | (0.1 – 1.5) μM (57) | (150 – 250) nM (75) |
| *n* | 2 | 2 | 2 | 2 (76) |
| 𝒜<sub>*n*</sub> | 0.071 – 0.22 | 0.01 – 0.32 | 0.81 – 10 | 45 – 163 |

It is known that aggregation is a complex process that involves multiple steps. For our purposes, it suffices to adopt a minimal model for aggregation of substrate molecules. We assume that nucleation of misfolded substrates (M) results in the formation of a critical nucleus (A) of size *n*. We model it in terms of a quasi-equilibrated nucleation reaction, *n*M ⇌ A. The associated effective dissociation constant is 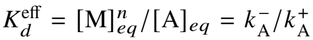 with units of (*conc*.)^*n*−1^. Motivated by the irreversible recovery of enzyme activity in urea-induced unfolding and refolding measurements (57, 58), we assume that chaperones remodel the substrate only when it is still in a monomeric soluble form (M or N). This would result in modulation of the kinetics along the pathways of M → U, N → U, and M → N. Then, the master equation for the IAM together with the collective nucleation process depicted in Fig. 1A, reads,

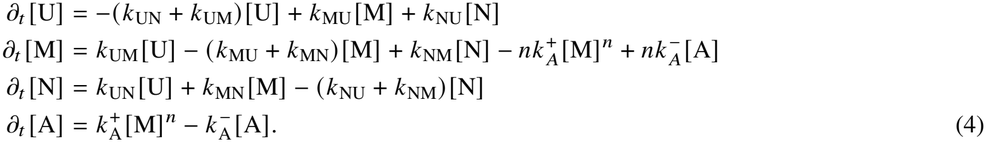

Note that all the reaction channels in Fig. 1 are reversible, first due to the presence of chaperone activity, and second due to the reversible nature of nucleation reaction between M and A. Our theory is concerned with the time scale, when the whole concentration of the substrate *C*_0_ = [U] + [M] + [N] + *n* [A] is conserved, establishing steady states before the irreversible aggregation (and depletion of A) occurs. The irreversible part of aggregation process which will deplete the early nuclei (A) from our model is effectively separated in time since such a process takes place on much longer time scale (59–61). The steady-state solutions of Eq. (4) may be expressed in terms of [A]^*ss*^ and can be calculated by setting *∂*_*t*_ [X]^*ss*^ = 0 with X *∈* {U, M, N, A}:

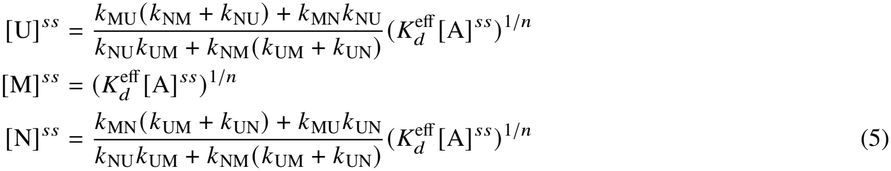

Substituting the expressions of [U]^*ss*^ and [M]^*ss*^ and [N]^*ss*^ in Eq. (5) into the mass conservation law,

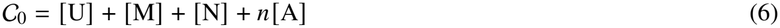

where *C*_0_ is the total substrate concentration, we obtain an algebraic equation for [A]^*ss*^. It is given by,

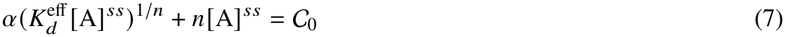

where *α* is a dimensionless parameter that is expressed in terms of all the rate constants in the kinetic model of IAM (Fig. 1),

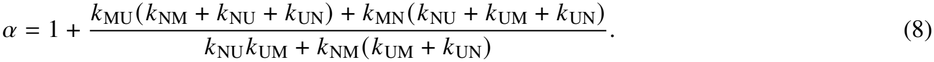

Eq. (7) can be recast to a more compact form by defining 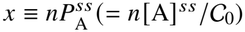 and 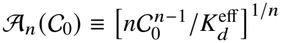

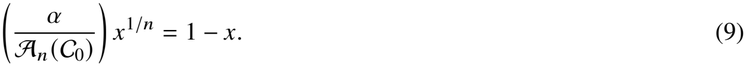

Note that *A*_*n*_ (C_0_), a dimensionless parameter, involves the total substrate concentration C_0_ and the effective dissociation constant of aggregate to the misfolded substrate 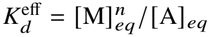. In the absence of chaperone, most of the substrates are present as either the misfolded or the aggregate state. Thus, the fraction of aggregated substrates may be approximated as the ratio of M and A states,

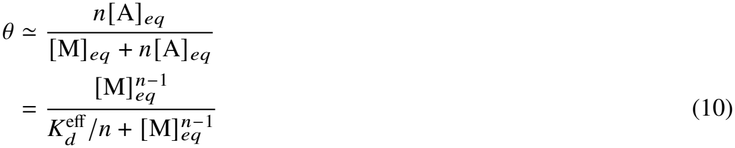

Then, we define the critical concentration of aggregate formation *c*^*\**^ as the concentration at which half of the substrate population is incorporated into aggregates (*θ* = 1/2), namely,

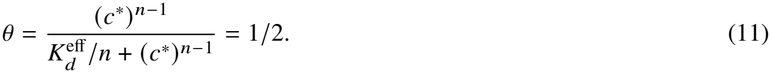

This allows one to express 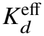 and *A*_*n*_ (*C*_0_) in terms of *c*^*\**^.

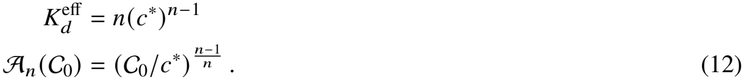

We interpret *A*_*n*_ (*C*_0_) as an *aggregation propensity* which quantifies how far the substrate concentration exceeds the nucleation threshold for aggregation. *A*_*n*_ *≳* 1 corresponds to the aggregation-prone regime, whereas *A*_*n*_ ≪ 1 corresponds to the dilute, aggregation-free regime.

The probability of aggregate formation 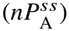, corresponding to the root of Eq. (9), makes a sharp transition from 1 to 0 with increasing *α*/*A*_*n*_ (*C*_0_). It gets more cooperative with *n* (see Fig. 2). Estimating the crossover by setting *x* ≈ 1/2 in Eq. (9), we identify the crossover points displayed in Fig. 2 approximately at *α*/*A*_*n*_ (*C*_0_) ≈ (1/2)^1−1/*n*^. Figure 2 plots the solution of Eq. (9), 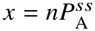, as a function of dimensionless parameter *λ* ≡ *α*/*A*_*n*_ (*C*_0_). Asymptotically, 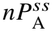 behaves as,

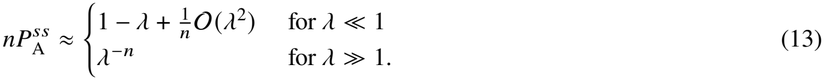

**Figure 2:**
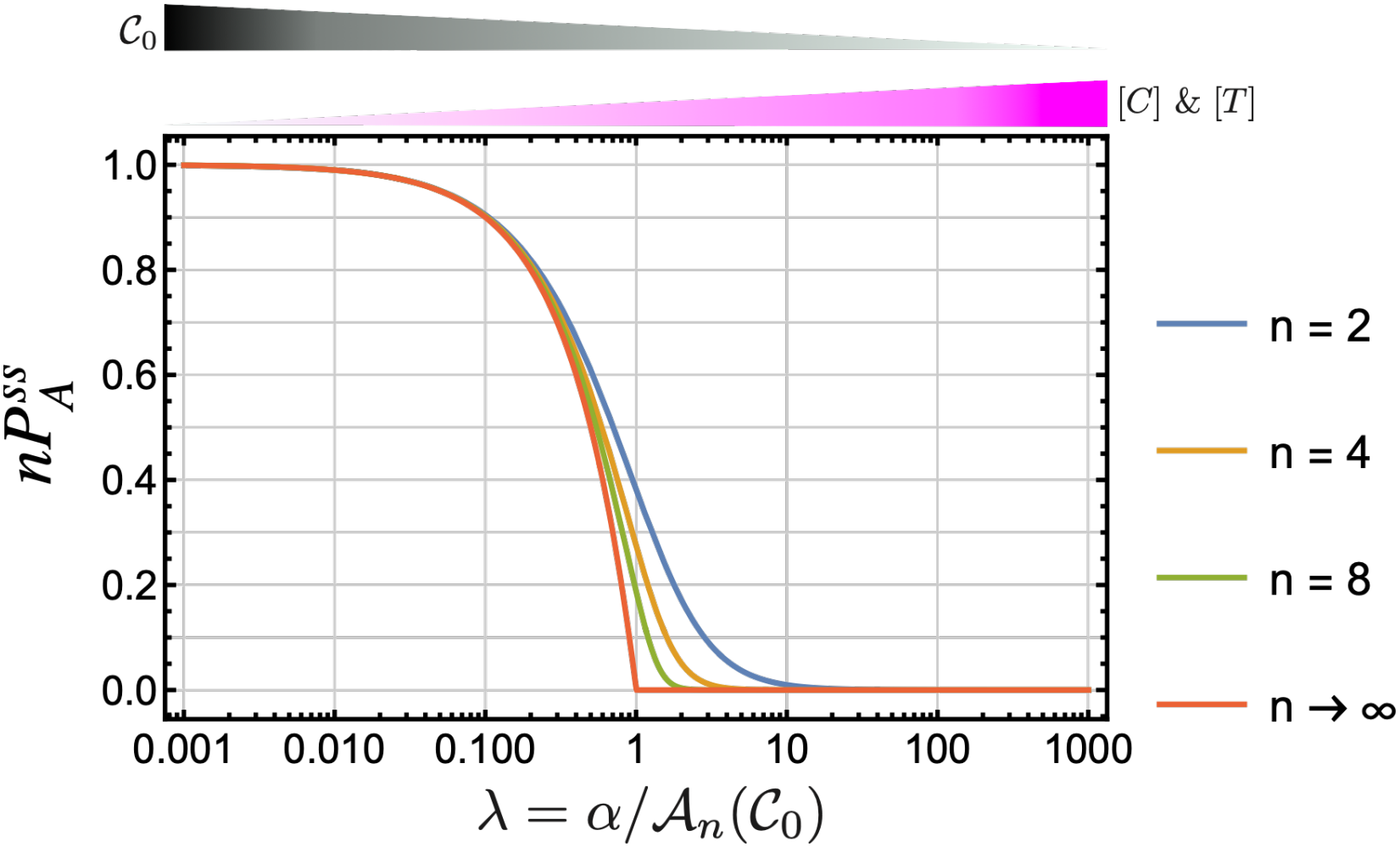
Probability of aggregation formation 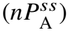 as a function of the dimensionless kinetic control parameter *λ* = *α*/*A*_*n*_ (*C*_0_) for *n* = 2, 4, 8, ∞. It increases with chaperone and ATP concentrations ([*C*] and [*T* ]), but decreases with total protein concentration (*C*_0_) in cells.

To prevent aggregation 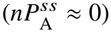, the condition *λ* ≫ 1 should be satisfied. The explicit expression of *α* (Eq. (8)) substituted to the inequality *α* ≫ *A* _*n*_ (*C*_0_) yields an inequality that the chaperone-induced unfolding rate of misfolded state *k*_MU_ should satisfy,

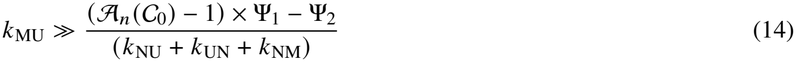

with Ψ_1_ ≡ *k*_UM_*k*_NU_ + *k*_NM_ (*k*_UM_ + *k*_UN_) and Ψ_2_ ≡ *k*_MN_ (*k*_NU_ + *k*_UM_ + *k*_UN_). As long as *A*_*n*_ (*C*_0_) < 1, the numerator is negative regardless of the relation between Ψ_1_ and Ψ_2_. Since *k*_MU_ is a positive independent parameter (rate constant), the inequality always holds for *A*_*n*_ (*C*_0_) < 1. On the other hand, for *A*_*n*_ (*C*_0_) > 1 and (*A*_*n*_ (*C*_0_) – 1) Ψ_1_ > Ψ_2_, the right hand side of Eq. (14) is the minimal value for *k*_MU_ required to satisfy the homeostasis criterion.

To arrive at the condition that *k*_MU_ must satisfy, let us first note that encapsulation of the substrate protein in GroEL/ES chaperonin cage is thought to increase the thermodynamic drive from {M} to N (37, 62–64). However, single molecule measurement of dihydrofolate reductase inside the cage showed substantial reduction in protein stability by *≳* 5 kcal/mol compared to that in the bulk solution (49). Furthermore, it was found that for rhodanese, the kinetic rate associated with caging-induced transition to the native state slowed down inside the GroEL cavity (65). Aside from the significance of these thermodynamic and kinetic measurements addressing the passive caging effect, the transition rates between M and N states are negligible in comparison with other rates when the chaperone is active (*k*_MN_, *k*_NM_ ≈ (10^−6^ − 10^−2^) min^−1^ ≪ {*k*_XY_}. See Table S1-S3 in Ref. (15)). Given this considerations, it is legitimate to eliminate the terms associated with *k*_MN_ and *k*_NM_ in Eq. (14) for A_*n*_ (C_0_) > 1. This allows us to simplify the expression as,

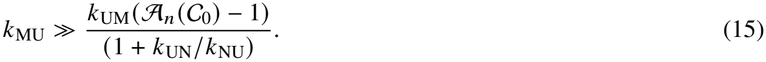

Next, under the typical condition that the chaperone-induced unfolding of native state is slower than the fast track kinetics (*k*_UN_/*k*_NU_ ≫ 1), one can rewrite this inequality as

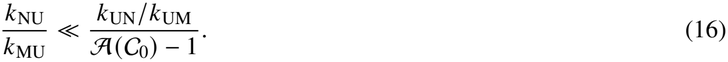

This inequality is finally cast into the form demonstrated in Eq. (17) using the definition of *κ* given in Eq. (2). We used *k*_UN_ /*k*_UM_ = Φ /(1 − Φ) ≈ Φ (Eq. (1)) for the stringent substrates (Φ ≪ 1) considered here. Although the arguments leading to Eq. (17) seem specific to GroEL/ES, they can be applied equally to other protein and RNA chaperones. The only requirement is that the protein or RNA chaperone be more selective in its action towards the misfolded conformations than the native state.

## RESULTS

### Homeostasis criterion

The enzymatic activity of proteins, resulting from urea-induced unfolding and refolding experiments carried out *in vitro* at high protein concentration, is often less than 100 % (57). Even in the presence of chaperone, full recovery of activity does not occur (58). Aggregation of proteins that occurs at high concentrations could be the major cause of irreversibility (66). Misfolded substrate proteins (SPs), whose hydrophobic patches are exposed to the molecular surface, can potentially form aggregates especially when the misfolded conformers accumulate beyond their nucleation threshold (18, 40, 67, 68).

Aggregation beyond the nucleation of monomers proceeds via multistep processes. For filamentous amyloid-like aggregate, the nucleation-elongation framework assumes that the primary nucleation is followed by elongation, secondary nucleation, and fragmentation (59, 61, 69). However, mature aggregates formed in these processes as in the A*β* fibrillogenesis (60) are generally inaccessible to chaperone remodeling. In formulating chaperone-mediated suppression of aggregation, our primary focus is on the earliest stage of aggregation, where kinetic competition between the nucleation of aggregation-prone conformers into small, reversible nuclei and chaperone-mediated resetting takes place.

If aggregation competes with assisted folding, then the efficiency of chaperones would be compromised, which could disrupt homeostasis. To maintain homeostasis, chaperone activity has to be sufficient to prevent aggregate formation. In order to derive a quantitative criterion for homeostasis maintenance, we incorporate a minimal model of aggregation within the IAM framework. We derive the following criterion expressed in terms of two IAM related parameters, the kinetic partition factor (Φ, an intrinsic property of folding of the substrates) and the chaperone selectivity (*κ* that depends on ATP and chaperone concentrations), and an additional variable that is associated with aggregation. The third parameter is, *A*_*n*_ (*C*_0_), the *aggregation propensity* defined below. Molecular chaperones suppress aggregation if the following inequality

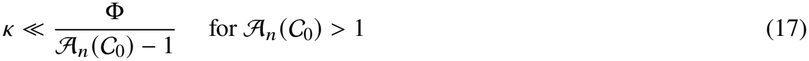

is satisfied (see Materials and Methods for the details of derivation). In Eq. (17), *A*_*n*_ (*C*_0_) is expressed as,

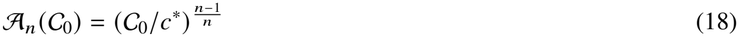

where *C*_0_ is the total substrate concentration, *c*^*\**^ is the threshold concentration for substrate aggregation, and *n* is the reaction order of aggregation reaction (see Eq. (12) in Materials and Methods). The active recognition factor *κ* (Eq. (2)) depends on ATP and chaperone concentrations. Thus, Eq. (17) defines a nonequilibrium kinetic boundary separating aggregation-free and aggregation-prone regimes.

Equation (17), expressed in terms of three experimentally measurable quantities, Φ, *κ*, and *A*_*n*_, is the central result of this study. It represents a minimal kinetic criterion for chaperone activity needed to suppress the onset of aggregation. A few comments about the implications of Eq. (17) are worth noting. (a) The functions of chaperones are usually discussed without regard to the competing aggregation reactions. For instance, it is thought that *κ* ≈ 0 (or *k*_NU_ ≪ *k*_MU_) for GroEL in majority of the *in vitro* experiments, where it is assumed that GroEL does not recognize the native state. However, it is only by using Eq. (17) one can assess the efficiency of the GroEL/ES machinery to prevent aggregation. (b) When *C*_0_ /*c*^*\**^ < 1, *A*_*n*_ (*C*_0_) is less than unity. Then, the assisted folding is discussed without aggregation being a factor. (c) If *C*_0_ /*c*^*\**^ > 1 then *A*_*n*_ (*C*_0_) is greater than unity. In this limit, which is realized in Rubisco (See Table 2), one has to consider Eq. (17) to assess the efficacy of the chaperones to prevent aggregation while assisting folding. (d) Finally, if |(*C*_0_ / *c*^*\**^) − 1| ∼ δ with δ being small and positive, it is unclear if Eq. (17) would be satisfied. However, it is also not obvious if such a condition is satisfied in nature.

These considerations show that regardless of the microscopic details of the chaperone/substrate system, to prevent aggregation of misfolding-prone proteins with small Φ in a crowded environment beyond a threshold (*A*_*n*_ (*C*_0_) > 1), the chaperone must be sufficiently selective to the misfolded substrate (small *κ*) to compensate for a small value of Φ/( *A*_*n*_ (*C*_0_) − 1).

### IAM parameters and aggregation propensity of representative chaperone/substrate systems

We are now in a position to assess the efficacy of chaperones in maintaining homeostasis in various chaperone/substrate systems. To do so, we first extract the required parameters from the literature (see Tables 1 and Table 2) in order to calculate the homeostasis criterion in Eq. (17). For the four substrate molecules with the cognate chaperones a complete experimental data set is available, thus allowing us to calculate the quantities needed to evaluate Eq. (17).

- *mtMDH*. The density of protein in mitochondrial matrix is ∼ 7.5 mg/mL (72). Noting that mtMDH, whose functional form is a dimer (*n* = 2) (77, 78), makes up ∼ (5 − 10) % of total matrix protein, we estimate the concentration is *C*_0_ ≈ (1 − 10) *µ*M. The dissociation constant of dimer/monomer equilibrium at misfolding-prone low pH (pH < 5) is *c*^*\**^ *≳* 200 *µ*M (79). Thus, it yields *C*_0_/*c*^*\**^ ≈ (0.005 − 0.05) and *A*_*n*_ ≈ (0.071 − 0.22) with *n* = 2.
- *Tetrahymena thermophila group I intron ribozyme*. Single *Tetrahymena thermophila* cells possess a macronucleus containing ∼ 9 × 10^3^ copies of the palindromic rDNA minichromosome, corresponding to ∼ 1.8 × 10^4^ rRNA transcription units (80), each carrying the group I intron (81). High speed transcription of these genes to sustain ribosome biogenesis leads to amplification of the total amount of group I intron ribozyme. Assuming ∼ 10^5^ ribozyme within a macronuclear volume of *T. thermophila* cell, ∼ (10 − 50) *µ*m^3^, we estimate that the effective ribozyme concentration is ∼ *O*(1) *µ*M. Because RNA has a highly charged phosphodiester backbone, nonspecific intermolecular association is strongly suppressed unless the electrostatic repulsion is significantly screened by multivalent counterions, such as Mg^2+^ and spermidine^3+^. This suggests that the concentration threshold for RNA oligomerization or condensation may be relatively high. No sharp aggregation threshold is explicitly documented for the *Tetrahymena* group I intron ribozyme; yet, an estimate of *c*^*\**^ ≈ (10^2^ − 10^4^) *µ*M can be suggested by converting the free energy of RNA tertiary interactions (Δ*G*_ter_ ≈ (1.8 − 5.5) kcal/mol) under physiological ionic conditions (82) into the concentration, i.e., 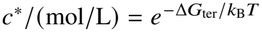 . Taking these numbers into account, we obtain C_0_/*c*^*\**^ ≈ (10^−4^ − 10^−1^) and A_*n*_ ≈ (0.01 − 0.32) with *n* = 2.
- *rhodanese*. The partition factor of rhodanese, Φ ≈ (0.05 − 0.10), is estimated from the regain of its enzyme activity in urea-induced unfolding and refolding measurements (71). Despite the lack of explicit data on chaperone-mediated folding of rhodanese at dilute protein concentration, the selectivity parameter *κ* for GroEL on rhodanese is expected not to differ dramatically from that of GroEL on other proteins, Rubisco and mtMDH, i.e., *κ* ≈ (1 − 10) × 10^−4^. In the mitochondral matrix of liver/kidney that abounds with rhodanese, rhodanese (M.W. ∼ 33 kDa) constitutes 0.1 − 1 % of the protein mass density, ∼ (200 − 300) mg/mL (83), which gives an estimate of C_0_ ∼ (1 − 10) *µ*M. For the aggregation threshold, we assume that *c*^*\**^ ∼ (0.1 − 1.5) *µ*M, based on the fact that urea-unfolded rhodanese begins to aggregate in range of (3.6 − 50) mg/mL in classic unassisted refolding measurement (57).
- *Rubisco*. Rubisco, the most abundant enzyme in the biosphere for CO_2_ fixation (84), is a hetero hexadecameric holoenzyme, *L*_8_*S*_8_, with its concentration *C*_0_ ≈ 0.5 mM in chloroplast stroma (73). Given that the typical diameter of the canonical plant Rubisco holoenzyme, *L*_8_*S*_8_, is 12 nm, the center-to-center spacing is ∼ 15 nm for 0.5 mM. For the large subunit monomer *RbcL*, whose proper folding is assisted by chloroplast chaperonin cpn60 (76), the effective concentration can be as high as ∼ 4 mM. Thus, its concentration in plant stroma is unusually high. The critical concentration for the onset of low-order aggregate formation, which may amount to the nucleation among nonnative intermediates, has been identified from FRET assay to be ∼ (150 − 250) nM (75). An assumption of *C*_0_ ≈ (0.5 – 4) mM and *c*^*\**^ ≈ (150 – 250) nM yields *C*_0_ / *c*^*\**^ ≈ 2.0 × 10^3^ − 2.7 × 10^4^ (We note parenthetically that the Rubisco concentration *in vitro* is on the order of 50 nM, which makes aggregation irrelevant (15). This is not the case *in vivo* as shown in the data in Table 2). It has been shown that the dimeric form of Rubisco, (*RbcL*) _2_, is the minimal structural unit of catalysis, and that the formation of functional dimer (76) competes with an unstable intermediate, Rubisco-I, that has a propensity to form biologically unproductive, incorrect dimer structures (76). The intermediate steps leading to the functional dimer formation are susceptible to nucleation-driven aggregation. Thus, with *n* = 2, the aggregation propensity is estimated to be *A*_2_ (*C* _0_) ≈ (45 − 163) ≫ 1. The concentration of chloroplast cpn60, [*C*] ∼ *O*(10) *µ*M (85), which is greater than that of bacterial chaperone GroEL (∼3 *µ*M (86)), reflects the high demand for preventing misfolding of Rubisco and promoting its correct assembly (87). When this range of chaperone concentration is used with ATP concentration of [*T* ] = 1 mM, we arrive at an estimate of *κ* ≈ (4.24 − 4.27) × 10^−4^.

### Kinetic phase diagram of chaperone-mediated suppression of aggregate formation

Figure 3 shows a kinetic phase diagram for chaperone-mediated suppression of aggregation, constructed using Eq. (17) with *n* = 2, the reaction order of which characterizes the four distinct substrate systems we examined above. The red curve depicts the boundary of homeostasis criterion (Eq. (17)), namely *κ*/Φ = 1/[*A*_2_(*C*_0_) − 1]. The dashed line divides the diagram into aggregation-prone and aggregation-free phases with respect to *A*_2_(*C*_0_) = 1. Depending on the aggregation propensity, quantified by *A*_2_(*C*_0_), and the relative chaperone activity, *κ*/Φ, the phase diagram divides into three regions.

**Figure 3:**
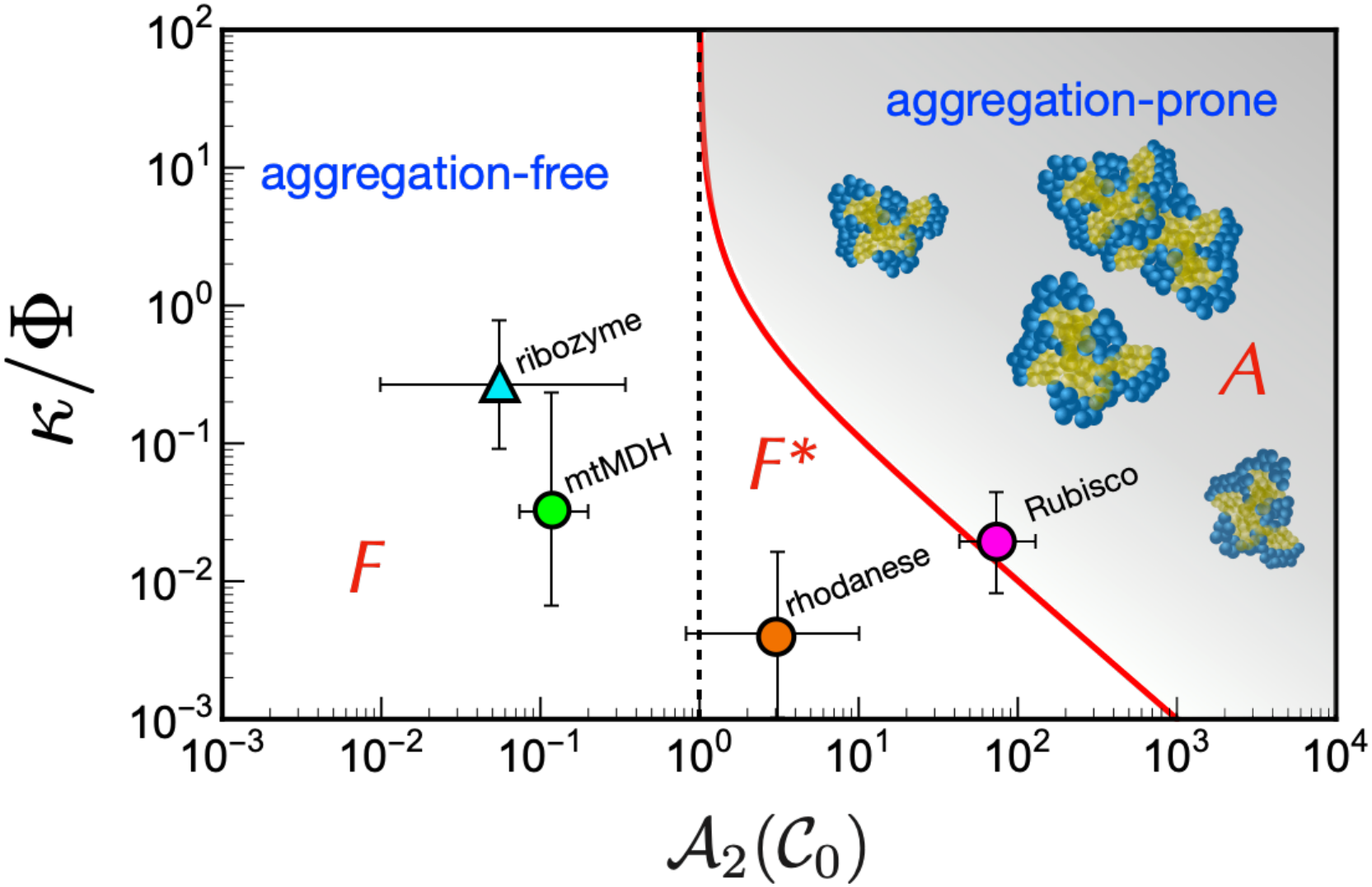
Kinetic phase diagram of chaperone-mediated suppression of aggregation (or condensation). The symbols with the error bar specify the parameter ranges of (*A*_2_(*C*_0_), *κ* / Φ) for cpn60/Rubisco (magenta circle), GroEL/mtMDH (green circle), CYT-19/*Tetrahymena* ribozyme (cyan triangle), and GroEL/rhodanese (orange circle).

1. “*F*” phase: *A*_2_(*C*_0_) < 1. The substrate concentration is below the nucleation threshold (*C* _0_ < *c*^*\**^). As a result, the substrate molecules do not aggregate, even if misfolded conformers are dominant in the population. Nevertheless, chaperone activity is required to enhance the generation of functionally competent substrates.
2. “*F*^*\**^” phase: *A*_2_(*C*_0_) > 1, *κ*/ Φ < 1/[*A*_2_(*C*_0_) − 1]. Substrates are aggregation-prone (*C* _0_ > *c*^*\**^) in the absence of chaperones, but their aggregate formation is prevented by a sufficient level of chaperone activity.
3. “*A*” phase: *A*_2_(*C*_0_) > 1, *κ* /Φ > 1/ [*A*_2_(*C*_0_) – 1] . The aggregation propensity exceeds the capacity of the chaperonin, resulting in aggregate formation.

Also, shown in Fig. 3 are the locations of the four chaperone/substrate systems in the (*A*_2_(*C*_0_), *κ* /Φ) plane. We placed them in the kinetic diagram using the parameter range discussed in the foregoing section and tabulated in Tables 1 and 2. Notably, all the chaperone/substrate systems except Rubisco, are squarely in the aggregation-free regions (*F* + *F*^*\**^ phase). Interestingly, Rubiso is on the borderline of the *F*^*\**^ and the *A* phases. For GroEL/mtMDH (green circle) and CYT-19/*T. thermophila* ribozyme (cyan triangle), belonging to the *F* phase, the cellular concentrations of both substrates are below the threshold, i.e., *C*_0_ /*c*^*\**^ ≪ 1 or *A*_2_(*C*_0_) < 1. Thus, regardless of the value of *κ*, the systems would not aggregate. Nevertheless, chaperones are required (Φ is small (see Table 2) to produce functionally competent substrates on biological timescales. Our prediction that neither mtMDH nor *T. thermophila* ribozyme, which are readily kinetically trapped (Φ is small), supports the absence of *in vivo* aggregation. On the other hand, rhodanese (orange circle) is in the *F*^*\**^ phase whereas Rubisco (magenta circle) is on the border between *F*^*\**^ and *A* phases. In both cases the chaperone activity on misfolded proteins prevents aggregation even though their cellular concentration is above the threshold value.

Of particular note is that the cpn60-cpn10 chaperonin system acting on Rubisco lies close to the boundary between *F*^*\**^ and *A* phases, indicating that it operates near the physical limit of the homeostasis criterion (Eq. (17)).

## DISCUSSION

The chaperone-mediated homeostasis inequality (Eq. (17)), expressed in terms of experimentally measurable parameters, *κ*, Φ, and *A*_*n*_, is the central result of this study. The IAM framework articulates the importance of chaperone-mediated resetting against the intrinsic aggregation propensity of nonnative states. Importantly, it shows that there is a minimal chaperone activity towards the non-native substrates (*k*_MU_) needed to prevent aggregation. For stringent substrates, with low Φ and high *A*_*n*_, the chaperone must be more selective to misfolded conformers (small *κ*) to maintain proteostasis. Thus, the interplay between *κ* (controlled by ATP and chaperone concentration), Φ (intrinsic to folding in the absence of chaperones and aggregation), and *A* _*n*_ (propensity of the substrates to aggregate) determine whether homeostasis can be maintained. Our theory shows that, although mtMDH and *Tetrahymena* ribozyme require chaperones for folding, their cellular concentrations are too low to form aggregate ( *A*(*C*_0_) < 1). On the other hand, the concentrations of rhodanese and Rubisco, are beyond the critical values for aggregation (*A*(*C*_0_) > 1). Nevertheless, their aggregation is prevented because the chaperone activity satisfies Eq. (17).

The chaperone/substrate pairs studied here (GroEL/mtMDH and GroEL/rhodanese) were selected based solely on the availability of experimental measurements. We do not suggest that they represent endogenous *E. coli* proteostasis systems. In particular, the concentration of mtMDH present in the mitochondria is well below the critical aggregation concentration, such that appreciable aggregation is not expected even in the absence of chaperones. Rhodanese. On the other hand, the mitochondrial protein that requires mtHsp60 for folding as mitochondrial chaperone system (88). Given the evolutionary and structural homology of GroEL with mtHsp60, we expect that their underlying chaperone mechanisms, and consequently the corresponding value of the kinetic parameter *κ* for rhodanese, are likely to be comparable to those of GroEL. Finally, the proposed theory is sufficiently general that it could used to analyze future experiments.

*Rubisco*: It is worth emphasizing that the cpn60-mediated homeostasis of Rubisco is maintained near the boundary between *F*^*\**^ and *A* phases (Fig. 3), in contrast to other substrates, which lie well within the aggregation-free region (*F* + *F*^*\**^ phase). This finding can be understood in light of the unusual catalytic properties of Rubisco. Even in the properly assembled form of the holoenzyme, Rubisco is considered to be sluggish, yet Pareto-optimized enzyme, reflecting an evolutionary trade-off between catalytic rate and substrate specificity (89–93). Under physiological CO_2_ concentrations ( [CO_2_] ∼ 10 *µ*M), the effective carboxylation rate per active site is estimated to be only ∼ 0.03 *s*^−1^ (91), substantially lower than the turnover rate under CO_2_-saturating conditions, *k*_cat_ ∼ (1 − 10) *s*^−1^ (92, 94). It has been surmised that to keep up with the demand of high photosynthetic flux via carbon fixation despite its low catalytic rate, Rubisco must accumulate to exceptionally high concentrations in the chloroplast stroma (*C* _0_ ∼ 4 mM) (95). Such a high local concentration inevitably renders the misfolding-prone Rubisco to aggregate, increasing its aggregation propensity (*A*_*n*_). As a result, the system is at the edge of the boundary separating the (*F*^*\**^) and (*A*) phases. Thus, given the selectivity parameter *κ* of cpn60 on Rubisco, which should not differ greatly from that of GroEL, our finding of cpn60/Rubisco system on the homeostasis boundary suggests that the chloroplast chaperone system operates near the limit at which aggregation can still be controlled. The operation of cpn60 chaperonin near the proteostasis boundary is a consequence of a trade-off between the demands of maintaining high carbon-fixation flux and preserving proteostasis. This might well be another example of evolutionary pressure (96) that ensures that cpn60 activity is large enough to compensate for the high value of *A*_*n*_.

In the *E. coli*, the total protein concentration is ∼(3 – 5) mM, which is essentially the same range as Rubisco concentration in chloroplast. On the other hand, the concentration of the chaperonin GroEL/ES is ∼ 13 *µ*M (85). Thus, there exists a clear stoichiometric disparity between the concentrations of proteome and GroEL, as pointed out sometime ago (86). Lorimer estimated that there is a 36-fold gap between the maximal rate of GroEL-mediated folding (1660 chains/min/cell) and the minimal rate of polypeptide chain production *in vivo* (60,000 chains/min/cell). Thus, based solely on the stoichiometry argument, it can be concluded that GroEL, as a passive anti-aggregation device, can at best facilitate the folding of no more than 2 − 5 % of all the proteins in *E. coli* (86). This would also imply that only a tiny fraction of the total proteome represents the population of misfolding/aggregation-prone proteins. However, from the perspective of IAM that hypothesizes the multiple rounds of chaperone action, the key determinant of proteostasis is not the cellular ratio of chaperone-to-protein. Rather, it is the chaperone activity that should be sufficient to keep the concentration of aggregation-prone substrates below a threshold value, as suggested by the homeostasis inequality derived in this study.

### Crystallins

Crystallin proteins, which densely pack the vertebrate eye lens (*C* _0_ ≈ (15–20) mM) (97, 98), is well known for cataract formation in pathological state. They are very similar to Rubisco in terms of the protein concentrations and the requirement of chaperone activity. However, the chaperone mechanism (ATP-*independent* holdase mechanism (99–102)) is different from the one discussed here. Among *α* (5–7.5 mM) (103), *β* (4.6–8.8 mM), and *γ* crystallins (2.0–7.5 mM) (104) that constitute the cytoplasm of the eye lens, *α*-crystallin, which belongs to small heat shock protein (sHSP) family, acts as a molecular chaperone that suppresses aggregation of denatured or misfolded *β* and *γ*-crystallins upon heat denaturation (99). Unlike the IAM by GroEL or CYT-19 discussed here where a single chaperone can act on many substrates, the concentration of chaperone (*α*-crystallin) is nearly comparable to *β*- or *γ*-crystalllin, such that the chaperone-to-substrate stoichiometry ratio is 1:1 to 1:2. The vertebrate eye lens represents another biological system similar to Rubisco that requires protein homeostasis in which high protein concentration creates strong aggregation propensity that must be counteracted by finite chaperone capacity.

When *in vitro* measurement of *β*-crystallins was performed at ∼ 0.5 mg/ml ∼ 20 *µ*M, the proteins were found to aggregate (100), which means that *c*^*\**^ > 20 *µ*M. Thus, it can be surmised that the aggregation propensity *A*_*n*_(*C* _0_) of *β*-crystallins is much greater than unity. However, in the eye lens cytoplasm, there are as many *α*-crstallins as *β*-crystallins, assisting *β*-crystalline to correctly fold and suppress aggregation. The chaperone mechanism of *α*-crystallin is special in that chaperone action on substrate is realized in a stoichiometric, and thermodynamic fashion without consuming ATP. This does not precisely fit to our framework and has to be distinguished from the IAM mechanism and its homeostasis criterion discussed here. The main purpose of using crystallin proteins as another example is to show that A_*n*_ (C_0_) ≫ 1, like Rubisco.

### Regulatory Mechanism for IDPs

Finally, it is tempting to speculate about the role of chaperones in modulating the functions of intrinsically disordered proteins (IDPs), which are known to cause a number of neurodegenerative diseases (7). A modest generalization may be given from the perspective of the homeostasis criterion derived here. Unlike the globular proteins and RNA considered in the framework of KPM and IAM, Tau and *α*-synuclein, whose aggregation is closely linked to neurodegenerative disorders, lack a well-defined native (or ground) state. The monomer ensembles consist of a heterogeneous ensemble of structures. Thus, we take the liberty of interpreting the partition factor Φ in KPM as the fraction of molecules that remain in an ensemble of soluble states during a chaperoning cycle and *κ* being a factor quantifying the propensity of chaperone-mediated resetting to act on soluble versus aggregation-prone conformers. The cellular concentration of Tau in neurons is estimated to be *C*_0_ ∼ 2 *µ*M (105) (which is nearly 500 times smaller than the overlap concentration 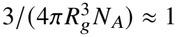 mM where *R*_*g*_ ≈ 6.5 nm is the size and *N*_*A*_ is the Avagadro’s number). The reported critical concentrations for the onset of nucleation of mutants are in the range of (0.1 – 1) *µ*M (106), suggesting *A*_2_ ∼ *O*(1) . Similarly, *α*-synuclein present in presynaptic terminals at concentrations of (10 – 100) *µ*M, begins to aggregate at > 0.4 *µ*M (107). Thus, for *n* ≈ 2 (108, 109), the aggregation propensity of both Tau and *α*-synuclein is *A*_2_ *≳* (1 − 10), suggestive of the need for chaperone. This finding is consistent with the existing studies showing that Hsp70-family of chaperones, together with J-domain cochaperones and small heat-shock proteins, suppress oligomerization and fibrillization of both Tau and *α*-synuclein (110, 111). It was shown that the level of Hsp70 and 90 determined the solubility of Tau protein and the association with microtubules in transgenic mice (110). Thus, direct association of Tau with chaperones is needed for proper function. Similarly, *in vitro* and in-cell NMR experiments suggest that a group of chaperones transiently interact with *α*-synuclein to prevent aggregation (111, 112).

Within our IAM framework, neurodegenerative aggregation can be interpreted as a violation of the homeostasis inequality, caused either by an increase in *A*_*n*_ or by degradation of chaperone selectivity, *κ*. Aging, ATP depletion, oxidative stress, post-translational modification, and elevated local concentration can all effectively increase *A*_*n*_, while impairing chaperone activity. Our theoretical framework establishing the homeostasis boundary provides a new avenue towards the quantitative interpretation of proteostasis collapse in aging and neurodegenerative diseases (3, 113, 114). Indeed, the breakdown of chaperone function is often invoked to explain the onset of diseases as one ages (114).

## CONCLUDING REMARKS

In presenting the main results, we assumed that the aggregation reaction could be described using *n* = 2, which means that the size of the critical “nucleus” is two. This is not a limitation because the kinetic diagram of states in Figure 2 shows that there is little qualitative change for *n* > 2. In this sense the major conclusions depend little on the details of the aggregation mechanism. Our study raises an interesting question: what determines the concentrations of various cellular components? In the very narrow context of chaperones examined here theoretically, it appears that the cellular concentration of chaperones together with ATP-driven folding rates have evolved to keep the substrates largely in the aggregation free region (see Figure 3). A more general answer to the question posed above is beyond the scope of this study.

## AUTHOR CONTRIBUTIONS

CH and DT designed research; CH, DT and PSP performed research; and CH and DT wrote the paper.

## ACKNOWLEDGMENTS

We acknowledge the support from KIAS individual grants CG085601 (PSP) and CG035003 (CH) at the Korea Institute for Advanced Study. DT is grateful to the National Science Foundation for support (grant CHE 2320256). Additional support by the Welch Foundation (grant F-0019) administered through the Collie-Welch Regents is gratefully acknowledged.

## Notes

### Competing Interest Statement

The authors have declared no competing interest.

